# A bioinformatics-based design of a multi-epitope peptide vaccine against triple-negative breast cancer by targeting MAGE family, DMRT1, TAF7L, and MAEL cancer-testis antigens

**DOI:** 10.64898/2026.12.20.775066

**Authors:** Maryam Sadat Mirzamostafa, Amirhossein Sakhteman, Shiva Hemmati, Aida Solhjoo

## Abstract

Lack of expression of estrogen receptor (ER), progesterone receptor (PR), and human epidermal growth factor receptor 2 (HER2) has made triple negative breast cancer (TNBC) as an aggressive subtype of breast cancer. It has limited therapeutic options as it is not responsive to endocrine therapy and anti-HER2 monoclonal antibodies. Recent advances in immunoinformatics have attracted the attention of many researchers in the development of cancer vaccines. The selection of target antigens considers a stepping stone in reverse vaccinology, as the expression of these antigens should be restricted to cancer cells to prevent the immune system from attacking healthy tissues and triggering an autoimmune response. Taking that into account, cancer-testis antigens (CTAs) represent promising features to be the target of cancer immunotherapy. The aim of this study is designing a CTA-based therapeutic cancer vaccine against TNBC. In this study, after RNA-Seq data analysis of TNBC cases in the GDC data portal, a set of CTAs; MAGE-A3, MAGE-A4, MAGE-C2, MAEL, DMRT1, and TAF7L was selected as targets of vaccine. The final multi-epitope peptide-based vaccine was composed of CTL and HTL epitopes as well as GM-CSF as an adjuvant. Finally, immunological, physicochemical, and structural properties of the vaccine construct and its interaction with GM-CSF receptor were evaluated. The results indicated that the final chimeric vaccine could be an effective immunotherapy approach in TNBC patients. However, to verify in silico results, in vitro and in vivo studies are required.

## Introduction

Breast cancer, as the most prevalent malignancy among women, has outpaced lung cancer in 2020 by an estimated 2.3 million worldwide new cases, taking fifth place as the leading cause of cancer death(1). Beginning with only 641,000 diagnosed cases in 1980, the annual increase rate of incidence is 3.2% during the past 40 years(2).

Breast cancer is considered a highly heterogeneous disease, and its morphological and molecular sub-typing is mandatory for optimal patient outcomes. Ductal carcinoma no special type (NST) and invasive lobular carcinoma (ILC) represent the two most prevalent histopathological types of invasive breast carcinoma, whereas ductal carcinoma in situ (DCIC) and lobular carcinoma in situ (LCIC) are their pre-invasive forms, respectively(3).

A 50-gene expression signature (PAM50) sub-typing classifies breast cancer into five intrinsic subtypes: luminal A, luminal B, HER2-enriched, basal-like, and normal-like(4). Despite the prognostic distinction of each of these molecular types, the complexity of using gene expression-based classification has led to limited clinical application of this sub-typing. The surrogate intrinsic sub-typing is a classification method for treatment purposes focusing on the immunohistochemical representation of pivotal biomarkers in breast cancer rather than gene expression assays(5). According to the American Society of Clinical Oncology (ASCO) and the College of American Pathologists (CAP), in the case of ER and PR status, nuclear staining in >1% of invasive tumor cells should be interpreted as hormone receptor-positive(6) and the HER2 status can be evaluated by Immunohistochemistry (IHC) and fluorescent in situ hybridization (FISH) technical approaches(7). As described by ASCO/CAP guideline, IHC scores should be categorized as negative, positive, and equivocal in samples with HER2 (0 or +1), +3, and +2, respectively. For Equivocal samples, another validation test is required(7). Based on the surrogate intrinsic approach, there are five molecular types of breast cancer: luminal A (oestrogen receptor (ER) and/or progesterone receptor (PgR) positive, HER2 negative, Ki-67 low), Luminal B-HER2 negative (ER and/or PgR positive, HER2 negative, Ki-67 high), Luminal B-HER2 positive (ER and/or PgR positive, Any Ki-67, HER2 over-expressed or amplified), non luminal-HER2 enriched (HER2 over-expressed or amplified, ER and PgR absent), and triple-negative (ER and PgR absent, HER2 negative)(5).

Triple-negative breast cancer (TNBC), Comparing to non-TNBC, has a higher distant recurrence in the first three years of diagnosis, poor prognosis, and low five-year survival rate, presenting it as a notorious subtype of breast cancer(8). Chemotherapy is the only systemic approach to treat TNBC since it does not respond to endocrine therapy and targeted molecular therapy due to the lack of hormone receptors and HER2 overexpression(9). Owing to limited current medical approaches in terms of TNBC treatment, finding new therapeutic methods can be promising. With the advent of using computational biology in the field of immunology, a new horizon in cancer immunotherapy is opening. Therapeutic cancer vaccines consider an emerging form of immunotherapy with the aim of provoking the adaptive immune system against cancerous cells. Among different types of tumor antigens, cancer-testis antigens (CTAs) possess unique features which make them potential targets for cancer vaccines. CTAs are an exclusive group of proteins mainly expressed by testicular germ cells and in various malignancies, the aberrant activation of genes results in testis gene expression in cancer cells(10). As reported by Old et al., cancer-testis genes can be classified into three groups: testis-restricted, testis/brain-restricted, and testis-selective. Testis selective genes are those expressed in testis and no more than two other somatic tissues (11). Given the immune-privileged feature of the testis, CT proteins elicit immune responses in cancer patients(11). Multiple cancer vaccine clinical trials support the safety and efficacy of CTAs as targets for immunotherapy(12).

The aim of this study was to design a multi-epitope vaccine against triple-negative breast cancer by targeting cancer testis antigens. In light of the above consideration, first, the RNA-Seq data of TNBC cases from the Genomic Data Commons Data Portal were retrieved and analyzed to select expressed CTAs in TNBC. Subsequently, immunoinformatic approaches were applied to predict MHC-I and MHC-II epitopes in selected CTAs. The predicted epitopes were assembled with appropriate linkers, and GM-CSF was fused to the N-terminal of the construct as an adjuvant. Ultimately, immunological, physicochemical, and structural properties of the vaccine construct were evaluated. A schematic preview of the workflow used in vaccine design is illustrated in Figure 1.

**Figure 1.**
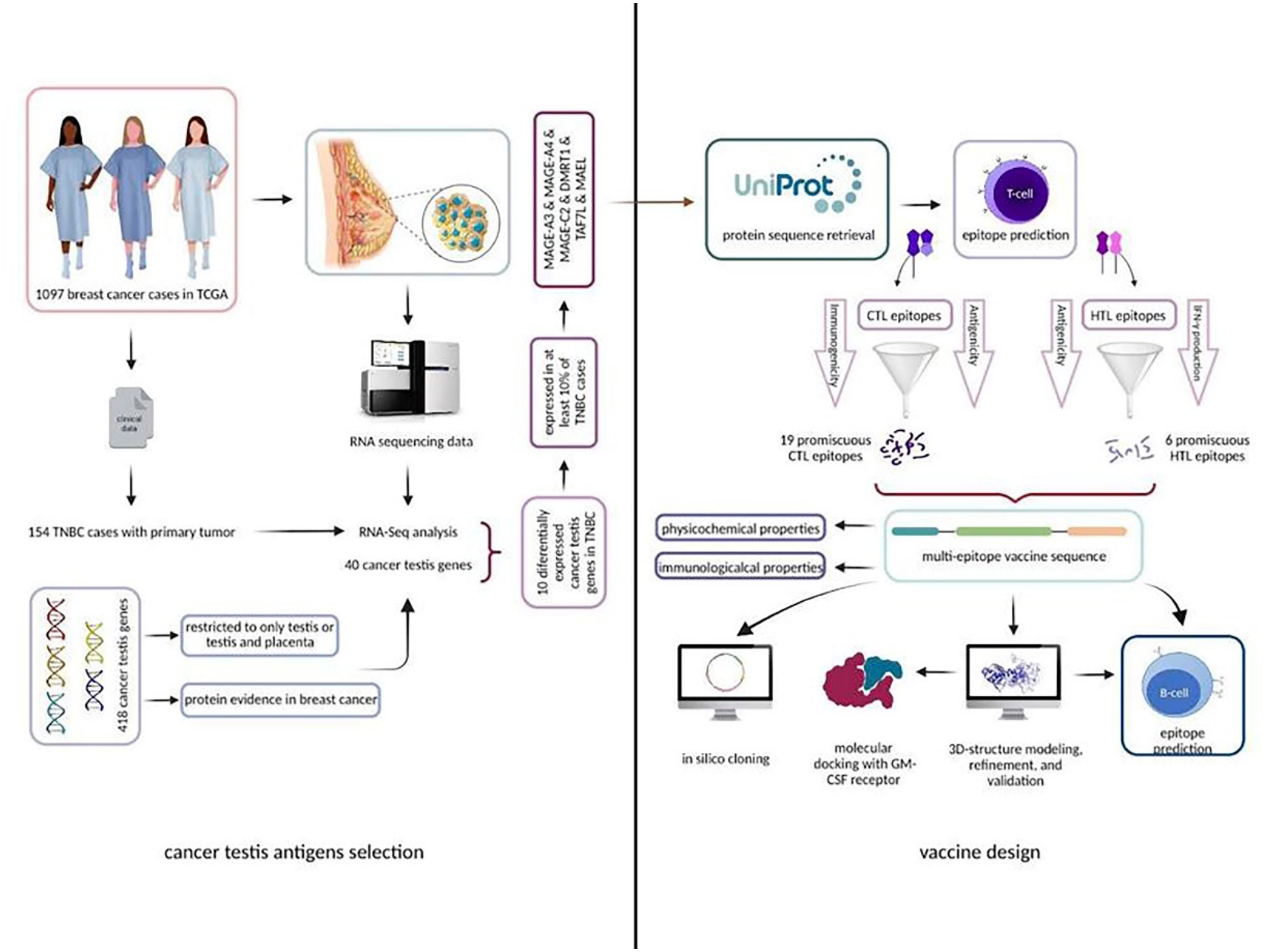
A schematic workflow of multi-epitope peptide-based vaccine design.

## Methods

### Selection of testicular specific proteins in breast cancer

A set of 418 testis-specific proteins were checked with Human Protein Atlas, and those whose expression in normal tissues was limited to only testis or testis and placenta and had evidence at the protein level in breast cancer based on the Human Protein Atlas (https://www.proteinatlas.org/) or literature were selected (13–22).

### Gene expression analysis of triple negative breast cancer patients TNBC patients selection

TCGA-BRCA clinical data were downloaded from the NCI Genomic Data Commons (GDC) data portal(23). Cases were considered as Triple Negative Breast Cancer if one of the following criteria was true(24):

1- Negative estrogen receptor (ER) and negative progesterone receptor (PR) and not positive HER2 fluorescence in situ hybridization (FISH) and negative HER2 IHC status and her2_score: 0 or1 or not available

2- Negative estrogen receptor (ER) and negative progesterone receptor (PR) and negative HER2 fluorescence in situ hybridization (FISH) and HER2 IHC status: Negative or Equivocal or Indeterminate or Not Evaluated

Out of 1097 TCGA-BRCA cases, 155 were considered as triple negative. Of which 154 were patients with the primary tumor, and one was metastatic.

### Gene expression analysis

Raw count data and FPKM data of TNBC cases with primary tumors were obtained from GDC. Differential expression analysis was performed on count data applying DESeq2 v 30.1 pipeline(25). FDR was controlled by the Benjamini-Hochberg method, and an adjusted *p*-value ≤0.05 was considered statistically significant. To shrink LFC, apeglm method(26) was used.

### Selecting Cancer Testis Antigens as targets for vaccine design

For each of CTAs selected in the previous step, log2 fold change and the percentage of expressed patients were assessed. Of those, CTAs with LFC ≥ 1.5 and the percentage of expressed cases ≥ 10 % were selected as targets of the TNBC cancer vaccine. For each gene, cases with read count ≥ 10 and FPKM value ≥ 0.3 were considered as expressed. The final set of CTAs was MAGEA3, MAGEA4, MAGEC2, DMRT1, TAF7L, and MAEL. In total, 106 triple negative patients out of 154 patients (68.83%) expressed at least one of these genes.

### Vaccine design

#### Cytotoxic T lymphocyte (CTL) and helper T lymphocyte (HTL) epitope prediction and selection

Protein sequences of selected cancer testis antigens were retrieved from UniProt (https://www.uniprot.org/) and submitted to the IEDB server (https://www.iedb.org)(27, 28). The IEDB recommended 2020.09 method (NetMHCpan EL 4.1(29)) was applied to predict CTL epitopes. For each protein sequence, the 9-mer and 10-mer epitopes with percentile rank < 0.5 were identified.

To predict HTL epitopes of each CTA sequence, TepiTool of IEDB was used. In this case, the two methods of 7-alleles(30) and 26 most frequent alleles for promiscuous binding were applied separately.

The 7-allele method prediction is based on the median of the consensus percentile ranks for 7 DR alleles (DRB1*03:01, DRB1*07:01, DRB1*15:01, DRB3*01:01, DRB3*02:02, DRB4*01:01, DRB5*01:01)(30). The default cutoff for the percentile rank (consensus percentile rank ≤ 20.0) was chosen. The 26-allele method is based on the number of most frequent alleles in the global population binding to the peptide with the consensus percentile rank of ≤ 20.0. The default cutoff of 50% alleles has opted for a number of alleles binding to determine binders.

To reduce the large number of predicted CTL epitopes, immunogenicity and antigenicity of each peptide sequence were screened applying Class I Immunogenicity tool(31) in the IEDB and VaxiJen v2.0 v. server (http://www.ddg-pharmfac.net/vaxijen/VaxiJen/VaxiJen.html) respectively. Epitopes with an immunogenicity score above 0 were considered immunogens. They were then submitted to the VaxiJen program to evaluate their potency to behave as an antigen. VaxiJen predicts the potential antigenicity of microbial, parasite, and tumor antigens with the prediction accuracy between 70% to 89%(32–34). The server provides a threshold of 0.5 for tumor models. In this study, 0.7 was determined as a cutoff for CTL epitopes antigenicity.

Predicted HTL epitopes were screened for antigenicity and their ability to induce IFN-γ production. In this case, the VaxiJen threshold was set at 0.5. To predict IFN-γ producing epitopes, IFNepitope server (https://webs.iiitd.edu.in/raghava/ifnepitope/design.php) was used(35). The Hybrid approach and IFN-gamma versus other cytokine models were selected to determine IFN-γ inducing HTL epitopes.

#### Construction of the chimeric vaccine sequence

In order to connect the selected epitopes from the previous step, appropriate linkers including EAAAK, GPGPG, HEYGAEALERAG, and AAY were used. To enhance the immunogenicity, GM-CSF was fused to the N-terminal region of the construct as an adjuvant. Then, CTL epitopes were added, followed by HTLs. Finally, a universal Pan DR epitope (PADRE–AKFVAAWTLKAAA) was also attached to the C-terminal part of the vaccine candidate to improve T helper lymphocyte response.

#### Antigenicity and allergenicity

To assess antigenicity of the final construct, VaxiJen v2.0 v. server was used with the threshold of 0.5 for tumor antigens. Allergenicity of the multi-epitope vaccine was predicted using AllerTOP server v2.0 v (https://www.ddg-pharmfac.net/AllerTOP/). This server applies ACC transformation of protein sequences into uniform equal-length vectors. The proteins are classified into allergen and non-allergen by the kNN algorithm based on a training set of 2427 known allergens and 2427 non-allergens(36).

#### Physicochemical characteristics of the vaccine

Physicochemical parameters of the vaccine construct were predicted using the ProtParam tool (https://web.expasy.org/protparam/). The ProtParam calculates Mw, theoretical pI, amino acid and atomic composition, number of negatively and positively charged residues, extinction coefficient, estimated half-life, instability index, aliphatic index, and grand average of hydropathicity (GRAVY) of the protein(37).

#### Secondary structure prediction

The PSIPRED server (http://bioinf.cs.ucl.ac.uk/psipred/) was used to predict the percentage of secondary structure components of the vaccine construct. This server analyses the output of PSI-BLAST (Position Specific Iterated - BLAST) by incorporating two feed-forward neural networks and achieves an accurate secondary structure prediction with an average Q3 score of 81.6%(38).

#### Tertiary structure modeling and refinement

The 3D structures of the parent proteins used in vaccine design were applied as templates to model the three-dimensional structure of the multi-epitope vaccine. For proteins without PDB files in the Protein Data Bank, the AlphaFold structures were applied to guide the modeling of the construct accordingly. The chimeric vaccine sequence consists of short sequences of MAGEA3, MAGEA4, MAGEC2, DMRT1, TAF7L and MAEL proteins as well as GM-CSF as adjuvants. Template IDs used for vaccine modeling are as follows: 4v0p, 2wa0, AF-P43358-F1, AF-Q9UBF1-F1, AF-Q9Y5R6-F1, AF-Q5H9L4-F1, AF-Q96JY0-F1, 5d70 and 5d71.

The templates were aligned to the vaccine sequence and 100 3D models were generated by MODELLER 10.1. The software applies an automated method to model protein structure comparatively by the satisfaction of spatial restraints(39). The generated model with the lowest DOPE score was submitted to MODELLER for loop refinement. The output model was further refined by GalaxyRefine (http://galaxy.seoklab.org/cgi-bin/submit.cgi?type=REFINE) to improve the quality of 3D model. GalaxyRefine method is based on initially rebuilding and repacking of the side chains followed by applying molecular dynamics simulation in order to attain overall structure relaxation(40).

#### Validation of the tertiary structure

In order to validate the refined tertiary structures of the vaccine, the ProSA-web server (https://prosa.services.came.sbg.ac.at/prosa.php) and Ramachandran Plot Server (https://zlab.umassmed/)(41) were used. The ProSA output is an overall quality score presented in a plot of scores that are related to all experimentally determined protein structures in the Protein Data Bank (PDB)(42, 43). The Ramachandran plot visualizes the dihedral angles of psi (ψ) and phi (φ) of residues in the protein structure(44). The server results include the percentage of amino acids in the highly preferred area, preferred area, and questionable area, which defines the quality of the modeled structure. The best predicted 3D refined model was selected as the final vaccine structure.

#### B-cell epitope prediction

Prediction of linear or continuous B cells epitopes was performed by applying the ABCpred server (http://crdd.osdd.net/raghava/abcpred). Epitopes with a length of 16 amino acid residues were identified with a threshold of 0.8. ABCpred is based on the recurrent neural network with an accuracy of 65.93%, trained on a data set of 700 non-redundant B-cell epitopes from Bcipep and 700 non-epitopes from Swiss-Prot databases(45). Conformational or discontinuous B-cell epitopes were also predicted using the ElliPro tool on the IEDB web server. ElliPro implements Thornton’s method and is based on the geometrical properties of protein structure without the need to be trained(46).

#### Molecular docking of the vaccine and GM-CSF receptor

The ClusPro 2.0 server (https://cluspro.org/login.php)(47–50) was used to predict the interactions between the vaccine structure and the GM-CSF receptor (PDB ID: 4NKQ). Because there was a ligand in the 4NKQ structure, this ligand was first removed from the PDB file. The selected refined model of the vaccine construct was submitted to the server as a ligand and the GM-CSF Receptor as a receptor. The LigPlot program was used to demonstrate the interactions between the amino acids of the vaccine construct and the GM-CSF receptor in the docked complex(51).

#### Molecular dynamic simulation

The molecular dynamic simulation was conducted by the iMOD server (http://imods.chaconlab.org) to check the stability and physical movement of the docked complex. This web server predicts the deformability, B-factor, eigenvalue, and covariance(52).

#### Codon optimization and in silico cloning

In order to perform back translation and codon optimization, the protein sequence of the vaccine was submitted to the Java Codon Adaptation Tool (JCat) server (http://www.prodoric.de/JCat), and *E. coli* (K12 strain) was selected as the host organism(53). The server provides two parameters; Codon Adaptation Index (CAI) and percentage of GC content. *XhoI* and *NcoI* restriction sites were introduced to the 5’ and 3’ ends of the construct, respectively. The vaccine sequence was cloned into the pET28a (+) vector using the SnapGene software.

## Results

### Selecting Cancer/Testis Antigens as targets for vaccine design

The expression pattern for 40 out of 418 testis protein-coding genes was restricted to only testis or testis and placenta in normal conditions and had the evidence at protein level in breast cancer as well (Table. S1). A total of 154 out of 1097 breast cancer cases in GDC were considered as triple negative with primary tumor. By applying DESeq2 package, the RNA-Seq count data of the TNBC patients were analyzed. Of 40 cancer testis genes, those with log2 Fold Change ≥ 1.5 and padj < 0.05, 20 were selected as differentially expressed (Table. S2). The percentage of expressed cases for each of the selected cancer testis genes was calculated. The cutoff values for expression of each gene were defined as raw count ≥ 10 and FPKM ≥ 0.3. Finally, a set of 6 differentially expressed cancer testis antigens which were expressed in at least 10% of TNBC patients were selected to be a target for the vaccine (Table. S3). It was seen that a total of 106 triple negative cases, which is equivalent to 68.83% of the subjected patient population, expressed at least one of these genes. These CTAs included: MAGEA3, MAGEA4, MAGEC2, DMRT1, TAF7L, and MAEL.

### Selecting T lymphocyte epitopes

IEDB server predicted CTL epitopes with percentile rank < 0.5 using the NetMHCpan EL 4.1 method and were subsequently screened for immunogenicity and antigenicity. A total of 105 epitopes with immunogenicity score > 0 and VaxiJen score > 0.7 were determined for vaccine design. Among them, 19 CTL epitopes that provided the most promiscuity were selected. To predict HTL epitopes, the 7-alleles method, and 26 most frequent alleles for promiscuous binding method of IEDB were applied. The identified HTL epitopes were checked for antigenicity and IFN-γ production. Finally, 6 HTL epitopes were chosen to be part of the chimeric vaccine in this study (Table. S4-S5).

### Construction of the chimeric vaccine sequence

A total of 19 CTL epitopes and 6 HTL epitopes were selected for vaccine design. Furthermore, the construct contained GM-CSF as an adjuvant and PADRE sequence as a universal HTL epitope. Appropriate linkers were used to merge different components of the multi-epitope vaccine. N terminal part of the vaccine started with a mature form of GM-CSF linked to the amino terminus of the multi-epitope sequence through EAAAK. CTL epitopes and HTLs were joined with the help of AAY and GPGPG, respectively. Meanwhile, the CTL region was connected to the HTL region with HEYGAEALERAG linker. In the end, a universal Pan DR epitope was fused to the C terminal portion of the vaccine to afford a construct with 513 residues (Figure 2).

**Figure 2.**
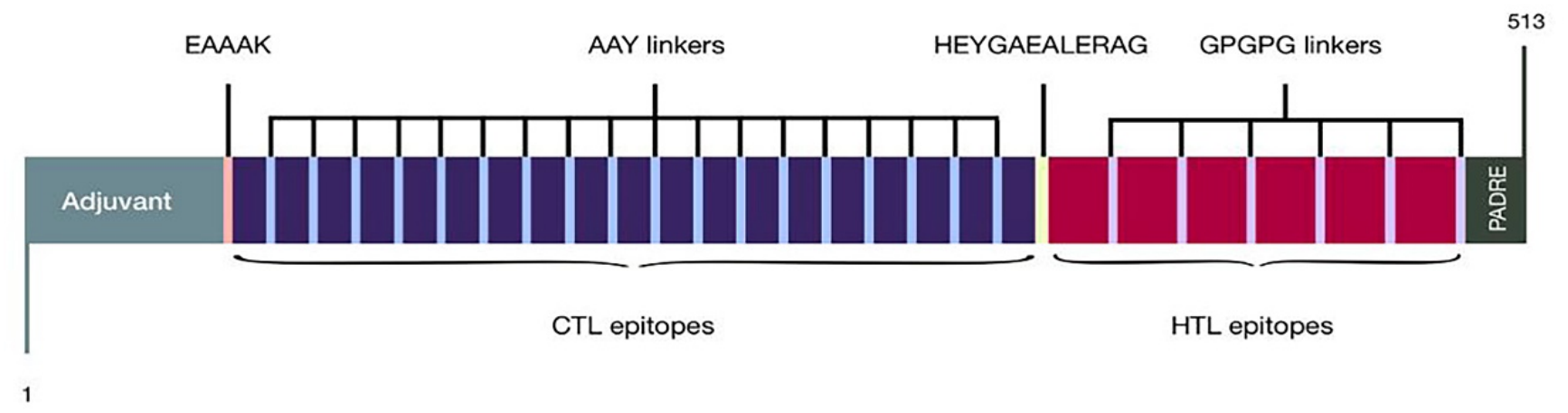
A schematic presentation of the multi-epitope vaccine construct.

### Immunological and physicochemical properties of the vaccine

The suggested vaccine construct was submitted to VaxiJen v2.0 for antigenicity prediction. The program considered the sequence of vaccine as an antigen with a score of 0.605. The allergenicity of the vaccine was also evaluated using the AllerTOP v2.0 program and was found to be non-allergenic. Physicochemical properties of the multi-epitope vaccine were calculated using ProtParam tool. Among these properties, the tool predicted an isoelectric point (pI) = 6.51, a molecular weight (Mw) = 56.78 kDa, and an instability index (II) = 37.32 for the protein. The vaccine was approximated to possess a half-life of >20 hours in yeast and >10 hours in *E. coli*. The aliphatic index and GRAVY score of the vaccine were reported to be 77.35 and -0.117, respectively. The secondary structure of the final vaccine was predicted using the PSIPRED server and it was revealed that the chimeric vaccine consisted of the alpha helix (46.00%), beta-strand (15.79%), and coil (38.21%) (Figure S1).

### Modeling, refinement and validation of the 3D structure of the vaccine

A total of one hundred 3D models were generated for the vaccine using the MODELLER 10.1 software. The best model with the lowest DOPE score was selected for loop refinement. To improve the quality of the structure, a refinement procedure was conducted on the best model using the GalaxyRefine server. In this process, the server creates five models for each submitted PDB file. In order to select the best-refined model, the Z-score and the percentage of amino acids in the favored region for the loop refined model (initial) as well as the GalaxyRefine output models were compared (Table. S6). Finally, GalaxyRefine output model 1 was selected for the next steps (Figure 3).

**Figure 3.**
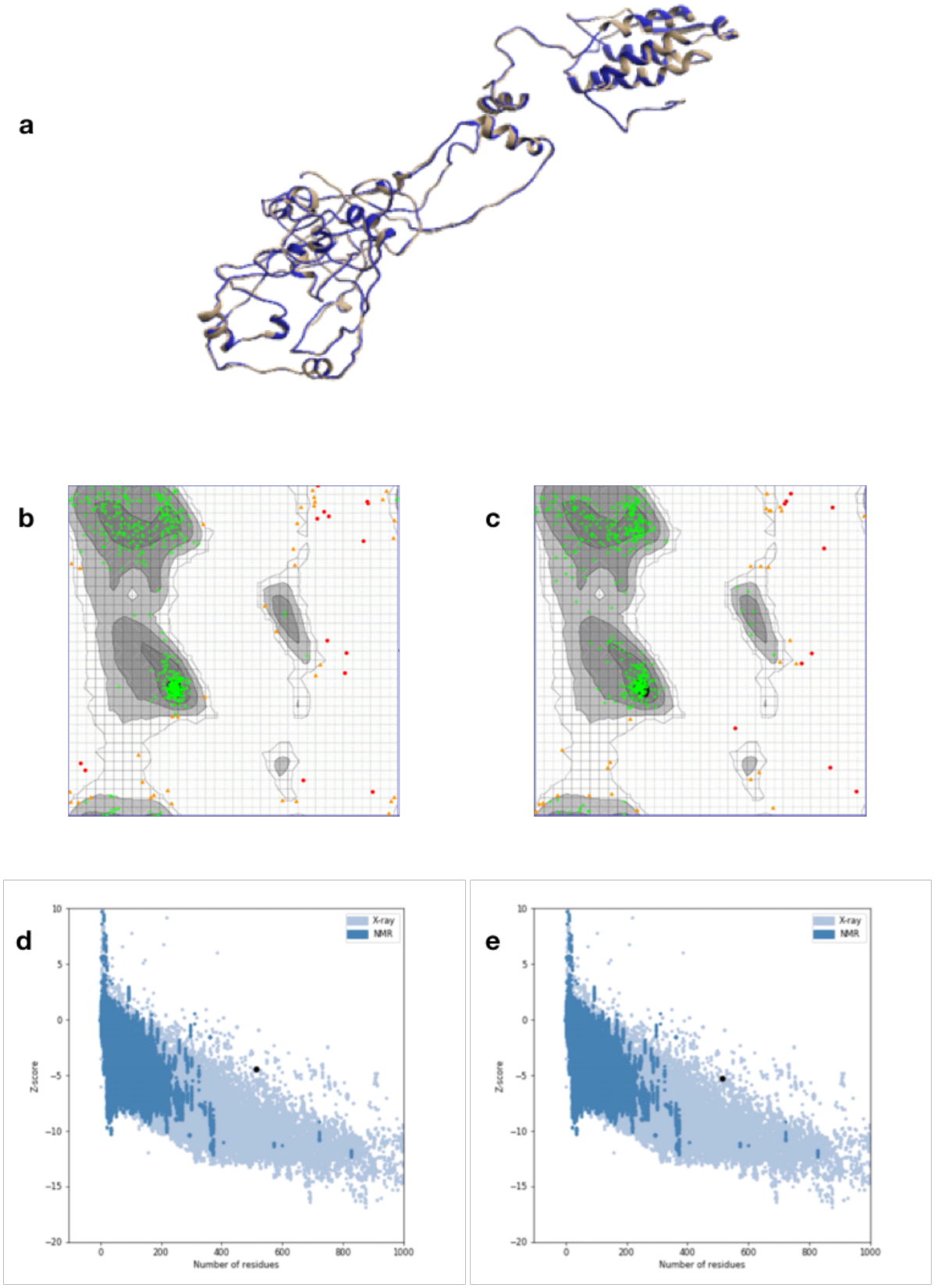
Modeling, refinement, and validation of the vaccine protein. (a) The initial model (tan) and refined model (medium blue) are superimposed. The representation was performed by UCSF Chimera. (b) In the initial model, 90.02%, 7.24%, and 2.74% of residues were in highly preferred, preferred, and questionable regions, respectively. (c) In the refined model 92.56% of residues were reside in highly preferred, 5.48% in preferred, and 1.96% in questionable regions. (d) Initial model with Z-score of –4.39. (e) Refined model with the Z-score of –5.23.

### B-cell epitope prediction

The ABCpred server predicted 21 linear epitopes (16-mer) with a score above 0.8 (Table. S7). Ellipro also predicted ten conformational B-cell epitopes in the tertiary structure of the vaccine (Figure S2). The scores for the predicted conformational B-cell epitopes ranged from 0.503 to 0.774 (Table. S8).

### Interaction of vaccine with GM-CSF receptor

Evaluation of possible interactions between the vaccine structure and the GM-CSF receptor (PDB ID: 4NKQ) was performed using the ClusPro 2.0 server. Among the generated clusters, the one with the lowest energy of –254.1 was selected as the best ligand-receptor complex due to the position of the ligand with respect to the receptor. UCSF Chimera software was used to visualize the docking result (Figure 4). There were 14 hydrogen bonds and two salt bridges between the α chain of the receptor and vaccine. Also, ten hydrogen bonds and one salt bridge were formed between the βc chain and the vaccine. The interactions between the vaccine structure and GM-CSF receptor are demonstrated by LigPlot v2.2.5(51) (Figure 5). Involved residues in the formation of hydrogen bonds as well as the length of each bond are shown in Table. S9.

**Figure 4.**
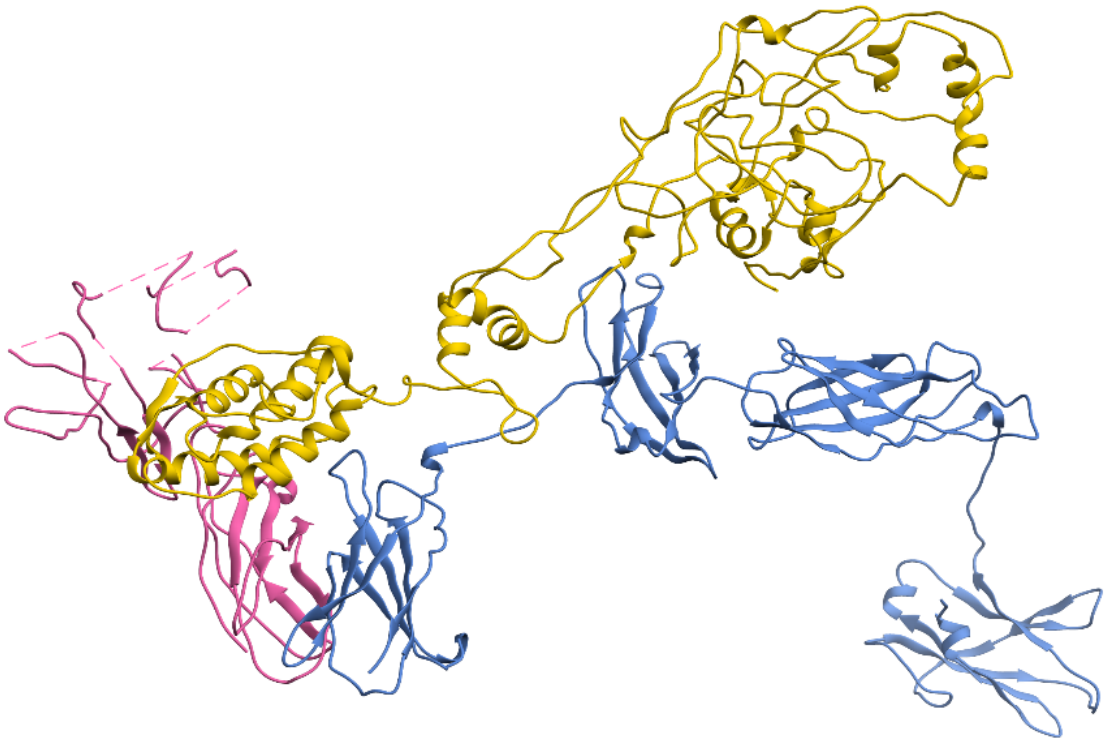
Docked complex of vaccine structure with GM-CSF receptor. The structure of the vaccine is shown in gold, and the α and βc chains of the GM-CSF receptor are shown in pink and blue, respectively. The illustration is generated by UCSF Chimera.

**Figure 5.**
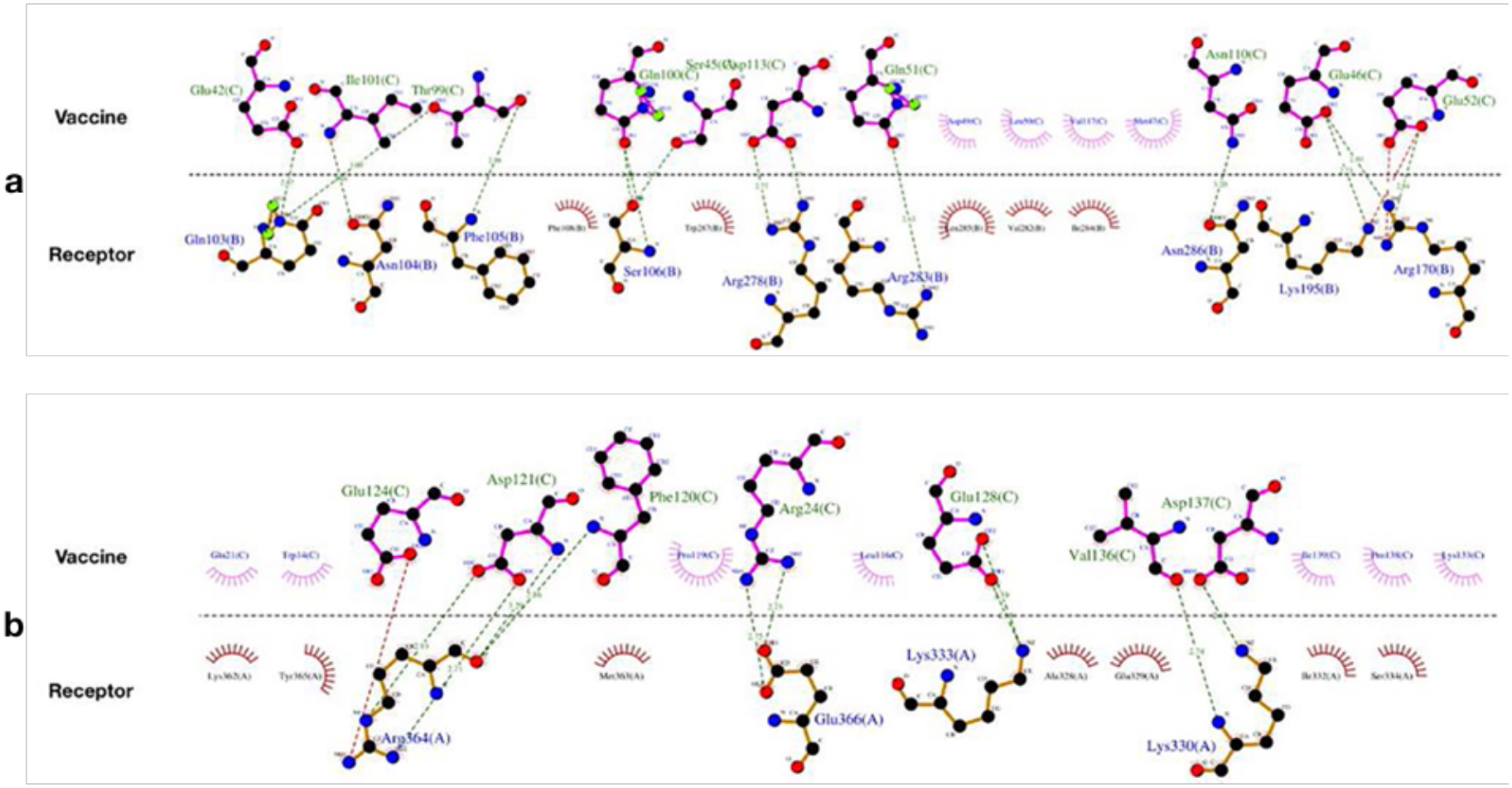
(a) Interaction between GM-CSF receptor (chain α) and vaccine. Hydrogen bonds are shown as green dots and salt bridges are shown as red dots. (b) Interaction between GM-CSF receptor (chain βc) and vaccine.

### Molecular dynamic simulation

Molecular dynamic simulation was done by iMOD sever. Figure 6a represents the deformability of the protein. High values are associated with flexible regions, and low values correspond to rigid areas. Hinges represent high deformability. The B-factor graph of the complex which is demonstrated in Figure 6b, visualizes the displacement of each residue in the docked complex and is proportional to the root mean square value. The eigenvalue of the complex was 1.840185e-07 (Figure 6c). This value shows the energy that is required for the structure deformation. The variance associated to individual normal mode (red) and cumulative (green) is displayed in Figure 6d. The covariance matrix (Figure 6e) demonstrates which pairs of residues are correlated (red), uncorrelated (white), and anti-correlated (blue). The elastic network model of the docked complex (Figure 6f), illustrates the stiffness of connection between atoms so that the darker grays represent the stiffer connections. Results from the iMODS simulation suggested that the vaccine construct and GM-CSF receptor complex was stable.

**Figure 6.**
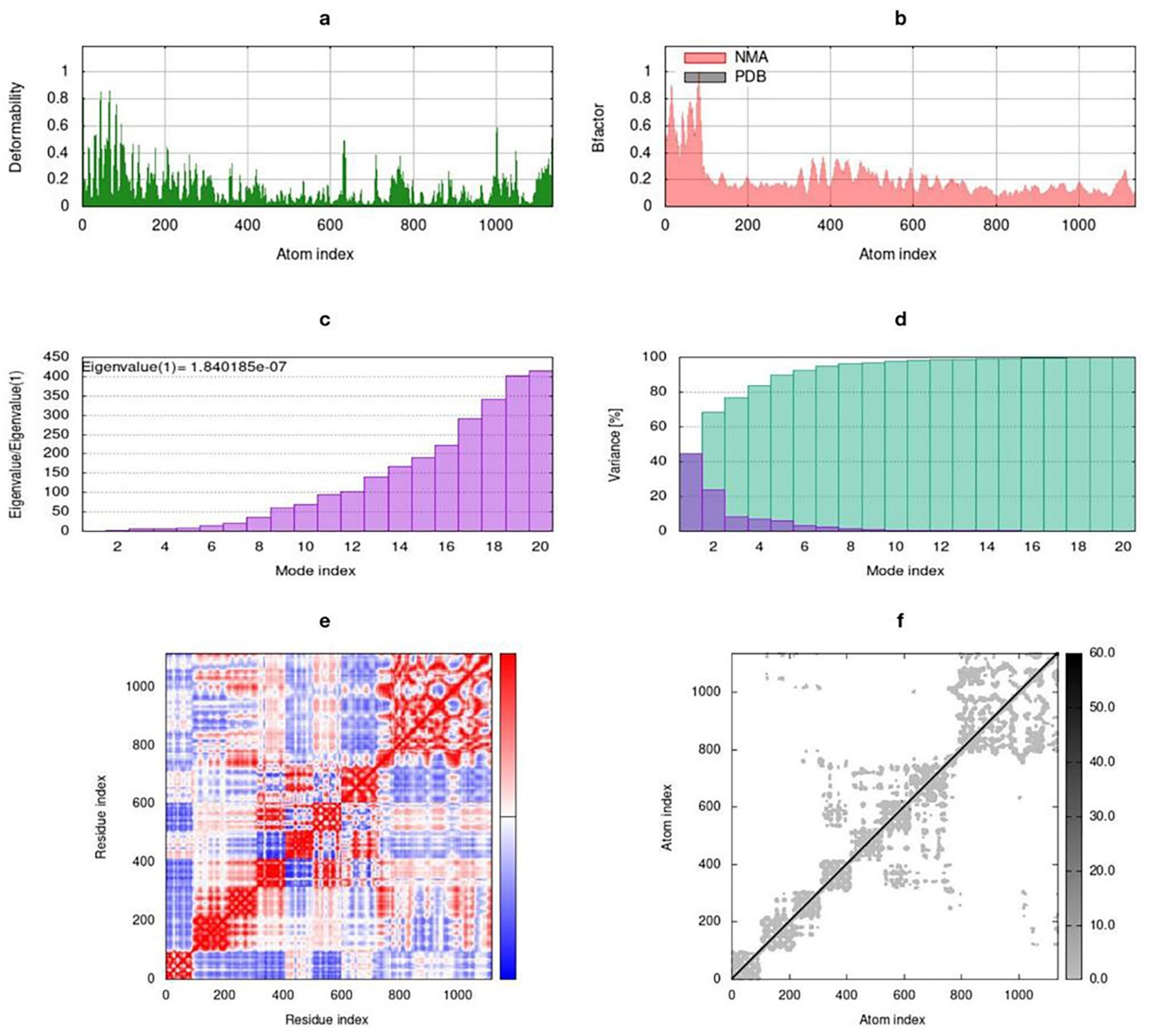
The molecular dynamic simulation of vaccine and GM-CSF receptor docked complex is generated by IMOD server. (a) The main chain deformability. (b) The B-factor plot. (c) The eigenvalues plot. (d) The variance plot. (e) The covariance map. (f) The elastic network model.

### Codon optimization and in silico cloning of the final vaccine construct

Codon optimization was performed by JCat. The CAI value of the optimized DNA sequence was 1.0 and the GC content was 53.41%. Finally, by means of SnapGene software, *XhoI* and *NcoI* restriction regions were added to the 5’ and 3’ of the sequence respectively. The nucleotide sequence of the vaccine was inserted into the pET-28a (+) expression vector (Figure 7).

**Figure 7.**
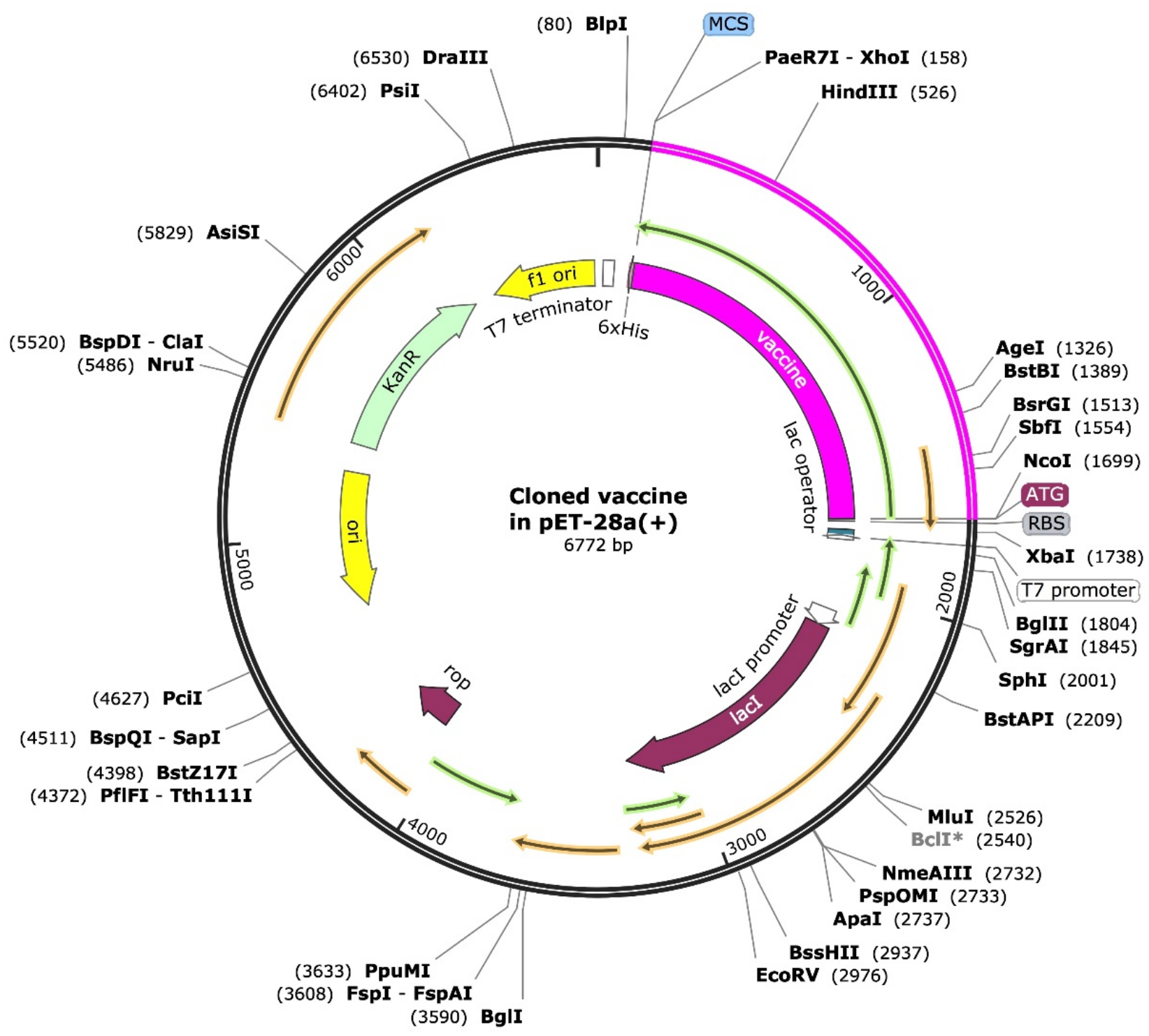
*In-silico* restriction cloning of the multi-epitope vaccine into the pET-28a (+) expression vector. The vaccine sequence is represented in pink color.

## Discussion

Breast cancer, as the most common malignant disease among women, is a heterogeneous disease at the molecular level and the treatment protocols depend on the expression of three biological markers, namely ER, PR, and HER2(1, 3). Lack of hormone receptors and HER2 characterized a notorious type of breast cancer, TNBC. Chemotherapy is the only choice of systemic treatment in triple-negative patients, and they are deprived of the benefits of hormone therapy and anti-HER2 monoclonal antibodies. The recent progress in high-throughput sequencing technologies and the widespread of omics analysis have broadened our insights into the heterogenicity of the cancerous cells(54) and provided us with a plethora of new targets for cancer treatment. These advances, along with the development of new methods for antigen delivery, have resurrected the attention of researchers to therapeutic cancer vaccines. A better understanding of the mechanisms of the immune response to the cancer cells and the use of immune checkpoint inhibitors in combination with cancer vaccines has increased the total response to this therapeutic approach(55). There are three main platforms of cancer vaccines; cellular onco-vaccines (whole cell tumor and dendritic cells vaccines), protein or peptide-based vaccines, and genetics vaccines (DNA and RNA based vaccines)(56). The aim of this immunotherapy approach is to eradicate cancer cells by activating the adaptive immune system.

Cancer testis antigens adopt a set of characteristics that makes them appropriate targets for cancer immunotherapy approaches, including cancer vaccines. Although the normal expression of CTAs is limited to male germ cells, their high expression is ubiquitous throughout different cancer types. Moreover, oncogenic functions such as genomic instability, uncontrolled growth, apoptosis evasion, metastasis, and angiogenesis have been reported for multiple CTAs(57). In a previous study conducted by Wang et al., all human genes were classified into six different groups based on their expression pattern in the testis; 1: high-confidence testis-specific coding genes, 2: high-confidence testis-specific non-coding genes, 3: moderate-confidence testis-specific coding genes, 4: moderate-confidence testis-specific non-coding genes, 5: low-confidence testis-specific genes, 6a: genes with testis-specific transcripts, and 6b: genes without testis-specific transcripts. Also, in their study, 418 testis-specific proteins belonging to the group of high-confidence testis-specific coding genes were identified(58).

Measuring the expression of a gene at the protein level is more accurate than examining the mRNA level alone. The use of mRNA as an alternative parameter to CTA expression assumes that mRNA levels correlate with protein levels. Unfortunately, this assumption does not apply to many CTAs that undergo several processing steps, such as proteasome degradation and post-translational changes before antigen delivery(59). On the grounds of this, in the current study, 418 CTAs were checked with the Human Protein Atlas to select CTAs more precisely. Consequently, 40 cancer testis antigens whose expression in normal tissues was restricted to only testis or testis and placenta and had expression evidence at the protein level in breast cancer were selected. A key point in designing a non-personalized cancer vaccine is its coverage for the target population. To optimize this goal, the HTSeq-counts data of 154 TNBC cases were retrieved from the GDC data portal for RNA-Seq data analysis. A total of ten cancer testis genes out of 40 with LFC ≥ 1.5 were differentially expressed in the patients group. FPKM ≥ 0.3 and read count ≥ 10 were set as expression cutoff. Finally, a set of six CTA that were expressed in at least 10% of the triple-negative cases was selected as targets for vaccine design. This combination had coverage in 68.8% of TNBC cases. In other word, 106 out of 154 have expressed at least one of these 6 genes; MAGEA3, MAGEA4, MAGEC2, DMRT1, TAF7L, and MAEL. In the study of Parvizpour et al., the vaccine candidate targeted the MAGE-A family and NY-ESO-1(60).

In the next step, appropriate CTL and HTL epitopes were predicted based on MHC binding affinity, antigenicity, and promiscuity. To enhance humoral and cellular immune response, GM-CSF was attached to the amino terminus of the vaccine as an adjuvant. This type of colony-stimulating factor has a pivotal role in the differentiation and maturation of granulocytes, macrophages, and dendritic cells(61, 62). GM-CSF-activated monocyte-derived dendritic cells augment differentiation of IL9-producing Th (Th9) cells and induce IL9-dependent antitumor CTLs activity(63).

The non-natural pan HLA-DR binding Epitope (PADRE) was fused to the carboxyl-terminus of the vaccine sequence due to its promiscuity for HLA-DR types. PADRE has the potential to overcome the extensive polymorphism of HLA-DR alleles with high or intermediate binding affinity for 15 out of 16 the most common HLA-DR molecules(64, 65). This 13 amino acid sequence is reported to be approximately 100-fold more potent than tetanus toxoid-derived universal epitope(66). CTL epitopes were fused together with an AAY linker to enhance the antigen processing and presentation in the Antigen Presenting Cells (APC)(67). AAY and HEYGAEALERAG have been defined as cleavage sites for the proteasome(68, 69), suggesting that the MHC-I epitopes would be generated in the cross-presentation process. Also, a short amino acid sequence, GPGPG, was used as a spacer to link HTL epitopes as it prevents the formation of junctional epitopes(70). In order to add the adjuvant to the multi-epitope vaccine, EAAAK was used as a rigid linker to curb the interaction of the adjuvant with other parts of the vaccine construct and provide a better connection between the adjuvant and its receptor(71).

The final vaccine protein was predicted as both antigenic and non-allergenic, suggesting its ability to provoke the immune system in a safe condition. The pI of the vaccine was 6.51, indicating that the vaccine is acidic at normal pH in the human body. The Mw of the vaccine was 56.78 kDa. The vaccine’s instability index was calculated to be 37.32, and since this value is below 40, the vaccine is a stable protein(37). The aliphatic index of the vaccine was calculated to be 77.35, representing a satisfactory thermostability for the protein(37, 72). The half-life of the designed vaccine was estimated to be >20 h in yeast and >10 h in *E. coli* which makes these two types of organisms appropriate for heterologous expression. The GRAVY value of -0.117 indicates that the vaccine, as a hydrophilic protein, can interact with water molecules(73).

The 3D model of the vaccine was refined in two steps; loop refinement and GalaxyRefine. In the Ramachandran diagram of the loop refined model, 90.02% of the amino acids were in the desired region, while this number reached 92.56% after structural refinement with GalaxyRefine. Also, Z-score before and after GalaxyRefine were –4.39 and –5.23, respectively, indicating that the final structure is closer to the native proteins.

Unlike T-cell epitopes that possess a linear structure, a great majority of B-cell epitopes are conformational. Conformational or discontinuous B-cell epitopes are formed by residues that are located in three-dimensional proximity but linear or continuous epitopes in the sequential form(74, 75). ABCpred and Ellipro predicted the presence of linear and discontinuous B-cell epitopes that enables the designed vaccine to induce humoral response. However, since the target of the cancer vaccine is autologous cells, and also by considering the fact that selected CTAs are intercellular proteins, induction of cellular immunity is more efficacious than humoral immunity.

By docking the vaccine with the GM-CSF receptor, it was observed that the multi-epitope vaccine in the adjuvant segment establishes several intermolecular interactions such as hydrogen bonds and salt bridges with both receptor subunits and possibly has the ability to activate the GM-CSF receptor. Interactions of GM-CSF with the α chain of GM-CSF receptor are required in the formation of binary complex and signaling. On the other hand, the βc chain is critical for high-affinity binding(76). The MD simulation was conducted on the docked complex and the results indicated that the complex of vaccine and receptor was stable(77).

Optimized vaccine sequence codons had a CAI of 1 and a GC content of 53.41%, representing satisfactory justifications that a CAI value of > 0.8 and GC content of 30-70% are necessary for better expression(78). Finally, the in-silico cloning was performed in pET-28a (+) as an expression vector.

## Conclusion

Chemotherapy is the only systemic treatment option for patients bearing TNBC as a notorious type of malignancy. Lack of targeted therapy, inability to benefit from hormone therapy and poor prognosis necessitate a great deal of effort to discover new treatments for TNBC. In this study, bioinformatics and immunoinformatic methods were applied to design a multi-epitope peptide-based vaccine against triple-negative breast cancer. The vaccine was constructed by joining CTL and HTL epitopes from differentially expressed CTAs in TNBC patients and also GM-CSF as an adjuvant. The structural, physicochemical and immunological properties of the proposed chimeric vaccine were satisfactory for future wet lab analysis.

## Data availability

The results published here are in whole or part based upon data generated by the TCGA Research Network: https://www.cancer.gov/tcga. The code used for RNA-Seq data analysis in the study is available on GitHub: https://github.com/Yasai1375/TNBCVacCode.git.

## Acknowledgements

This manuscript is part of the Pharm. D thesis of Maryam Mirzamostafa. Authors would like to thank Shiraz University of Medical Sciences, Shiraz, Iran, project number 26786.

## Author contributions

M.M. contributed in the data analysis, interpretation, and writing original draft. A.H.S. and A.R. conceptualized the study. A.S contributed in the analysis. A.H.S and S.H. supervised the project and edited the manuscript. All the authors reviewed and approved the final manuscript.

## References

1. Sung H, Ferlay J, Siegel RL, Laversanne M, Soerjomataram I, Jemal A, et al. Global cancer statistics 2020: GLOBOCAN estimates of incidence and mortality worldwide for 36 cancers in 185 countries. CA: a cancer journal for clinicians. 2021;71(3):209–49.

2. Forouzanfar MH, Foreman KJ, Delossantos AM, Lozano R, Lopez AD, Murray CJ, et al. Breast and cervical cancer in 187 countries between 1980 and 2010: a systematic analysis. The lancet. 2011;378(9801):1461–84.

3. Harbeck N, Penault-Llorca F, Cortes J, Gnant M, Houssami N, Poortmans P, et al. Cardoso. Breast cancer Nat Rev Dis Primers. 2019;5:66.

4. Parker JS, Mullins M, Cheang MC, Leung S, Voduc D, Vickery T, et al. Supervised risk predictor of breast cancer based on intrinsic subtypes. Journal of clinical oncology. 2009;27(8):1160.

5. Goldhirsch A, Winer EP, Coates A, Gelber R, Piccart-Gebhart M, Thürlimann B, et al. Personalizing the treatment of women with early breast cancer: highlights of the St Gallen International Expert Consensus on the Primary Therapy of Early Breast Cancer 2013. Annals of oncology. 2013;24(9):2206–23.

6. Hammond MEH, Hayes DF, Dowsett M, Allred DC, Hagerty KL, Badve S, et al. American Society of Clinical Oncology/College of American Pathologists guideline recommendations for immunohistochemical testing of estrogen and progesterone receptors in breast cancer (unabridged version). Archives of pathology & laboratory medicine. 2010;134(7):e48–e72.

7. Wolff AC, Hammond MEH, Allison KH, Harvey BE, Mangu PB, Bartlett JM, et al. Human epidermal growth factor receptor 2 testing in breast cancer: American Society of Clinical Oncology/College of American Pathologists clinical practice guideline focused update. Archives of pathology & laboratory medicine. 2018;142(11):1364–82.

8. Dent R, Trudeau M, Pritchard KI, Hanna WM, Kahn HK, Sawka CA, et al. Triple-negative breast cancer: clinical features and patterns of recurrence. Clinical cancer research. 2007;13(15):4429–34.

9. Senkus E, Kyriakides S, Ohno S, Penault-Llorca F, Poortmans P, Rutgers E, et al. Primary breast cancer: ESMO Clinical Practice Guidelines for diagnosis, treatment and follow-up. Annals of oncology. 2015;26:v8–v30.

10. Scanlan MJ, Gure AO, Jungbluth AA, Old LJ, Chen YT. Cancer/testis antigens: an expanding family of targets for cancer immunotherapy. Immunological reviews. 2002;188(1):22–32.

11. Hofmann O, Caballero OL, Stevenson BJ, Chen Y-T, Cohen T, Chua R, et al. Genome-wide analysis of cancer/testis gene expression. Proceedings of the National Academy of Sciences. 2008;105(51):20422–7.

12. Wei X, Chen F, Xin K, Wang Q, Yu L, Liu B, et al. Cancer-testis antigen peptide vaccine for cancer immunotherapy: progress and prospects. Translational oncology. 2019;12(5):733–8.

13. Curigliano G, Viale G, Ghioni M, Jungbluth A, Bagnardi V, Spagnoli G, et al. Cancer–testis antigen expression in triple-negative breast cancer. Annals of oncology. 2011;22(1):98–103.

14. Wascher R, Bostick P, Huynh K, Turner R, Qi K, Giuliano A, et al. Detection of MAGE-A3 in breast cancer patients’ sentinel lymph nodes. British journal of cancer. 2001;85(9):1340–6.

15. Xia L-P, Xu M, Chen Y, Shao W-W. Expression of MAGE-A11 in breast cancer tissues and its effects on the proliferation of breast cancer cells. Molecular Medicine Reports. 2013;7(1):254–8.

16. Krüger S, Ola V, Feller AC, Fischer D, Friedrich M. Expression of cancer-testis antigen CT7 (MAGE-C1) in breast cancer: an immunohistochemical study with emphasis on prognostic utility. Pathology & Oncology Research. 2007;13(2):91–6.

17. Yang F, Zhou X, Miao X, Zhang T, Hang X, Tie R, et al. MAGEC2, an epithelial-mesenchymal transition inducer, is associated with breast cancer metastasis. Breast cancer research and treatment. 2014;145(1):23–32.

18. Zhao Q, Xu W-t, Shalieer T. Pilot study on MAGE-C2 as a potential biomarker for triple-negative breast cancer. Disease Markers. 2016;2016.

19. Ademuyiwa FO, Bshara W, Attwood K, Morrison C, Edge SB, Ambrosone CB, et al. NY-ESO-1 cancer testis antigen demonstrates high immunogenicity in triple negative breast cancer. PloS one. 2012;7(6):e38783.

20. Kannan A, Philley JV, Hertweck KL, Ndetan H, Singh KP, Sivakumar S, et al. Cancer testis antigen promotes triple negative breast cancer metastasis and is traceable in the circulating extracellular vesicles. Scientific reports. 2019;9(1):1–12.

21. Uhlén M, Björling E, Agaton C, Szigyarto CA-K, Amini B, Andersen E, et al. A human protein atlas for normal and cancer tissues based on antibody proteomics. Molecular & cellular proteomics. 2005;4(12):1920–32.

22. Uhlen M, Zhang C, Lee S, Sjöstedt E, Fagerberg L, Bidkhori G, et al. A pathology atlas of the human cancer transcriptome. Science. 2017;357(6352):eaan2507.

23. Grossman RL, Heath AP, Ferretti V, Varmus HE, Lowy DR, Kibbe WA, et al. Toward a shared vision for cancer genomic data. New England Journal of Medicine. 2016;375(12):1109–12.

24. Craven KE, Gökmen-Polar Y, Badve SS. CIBERSORT analysis of TCGA and METABRIC identifies subgroups with better outcomes in triple negative breast cancer. Scientific reports. 2021;11(1):1–19.

25. Love MI, Huber W, Anders S. Moderated estimation of fold change and dispersion for RNA-seq data with DESeq2. Genome biology. 2014;15(12):1–21.

26. Zhu A, Ibrahim JG, Love MI. Heavy-tailed prior distributions for sequence count data: removing the noise and preserving large differences. Bioinformatics. 2019;35(12):2084–92.

27. Vita R, Mahajan S, Overton JA, Dhanda SK, Martini S, Cantrell JR, et al. The immune epitope database (IEDB): 2018 update. Nucleic acids research. 2019;47(D1):D339–D43.

28. UniProt: the universal protein knowledgebase in 2021. Nucleic acids research. 2021;49(D1):D480–D9.

29. Reynisson B, Alvarez B, Paul S, Peters B, Nielsen M. NetMHCpan-4.1 and NetMHCIIpan-4.0: improved predictions of MHC antigen presentation by concurrent motif deconvolution and integration of MS MHC eluted ligand data. Nucleic acids research. 2020;48(W1):W449–W54.

30. Paul S, Arlehamn CSL, Scriba TJ, Dillon MB, Oseroff C, Hinz D, et al. Development and validation of a broad scheme for prediction of HLA class II restricted T cell epitopes. Journal of immunological methods. 2015;422:28–34.

31. Calis JJ, Maybeno M, Greenbaum JA, Weiskopf D, De Silva AD, Sette A, et al. Properties of MHC class I presented peptides that enhance immunogenicity. PLoS computational biology. 2013;9(10):e1003266.

32. Doytchinova IA, Flower DR. VaxiJen: a server for prediction of protective antigens, tumour antigens and subunit vaccines. BMC bioinformatics. 2007;8(1):1–7.

33. Doytchinova IA, Flower DR. Identifying candidate subunit vaccines using an alignment-independent method based on principal amino acid properties. Vaccine. 2007;25(5):856–66.

34. Doytchinova IA, Flower DR. Bioinformatic approach for identifying parasite and fungal candidate subunit vaccines. Open Vaccine J. 2008;1(1):4.

35. Dhanda SK, Vir P, Raghava GP. Designing of interferon-gamma inducing MHC class-II binders. Biology direct. 2013;8(1):1–15.

36. Dimitrov I, Bangov I, Flower DR, Doytchinova I. AllerTOP v. 2—a server for in silico prediction of allergens. Journal of molecular modeling. 2014;20(6):1–6.

37. Gasteiger E, Hoogland C, Gattiker A, Wilkins MR, Appel RD, Bairoch A. Protein identification and analysis tools on the ExPASy server. The proteomics protocols handbook. 2005:571–607.

38. Jones DT. Protein secondary structure prediction based on position-specific scoring matrices. Journal of molecular biology. 1999;292(2):195–202.

39. Šali A, Blundell TL. Comparative protein modelling by satisfaction of spatial restraints. Journal of molecular biology. 1993;234(3):779–815.

40. Heo L, Park H, Seok C. GalaxyRefine: Protein structure refinement driven by side-chain repacking. Nucleic acids research. 2013;41(W1):W384–W8.

41. Anderson RJ, Weng Z, Campbell RK, Jiang X. Main-chain conformational tendencies of amino acids. Proteins: Structure, Function, and Bioinformatics. 2005;60(4):679–89.

42. Wiederstein M, Sippl MJ. ProSA-web: interactive web service for the recognition of errors in three-dimensional structures of proteins. Nucleic acids research. 2007;35(suppl_2):W407–W10.

43. Sippl MJ. Recognition of errors in three-dimensional structures of proteins. Proteins: Structure, Function, and Bioinformatics. 1993;17(4):355–62.

44. Rahmatabadi SS, Sadeghian I, Ghasemi Y, Sakhteman A, Hemmati S. Identification and characterization of a sterically robust phenylalanine ammonia-lyase among 481 natural isoforms through association of in silico and in vitro studies. Enzyme and microbial technology. 2019;122:36–54.

45. Saha S, Raghava GPS. Prediction of continuous B-cell epitopes in an antigen using recurrent neural network. Proteins: Structure, Function, and Bioinformatics. 2006;65(1):40–8.

46. Ponomarenko J, Bui H-H, Li W, Fusseder N, Bourne PE, Sette A, et al. ElliPro: a new structure-based tool for the prediction of antibody epitopes. BMC bioinformatics. 2008;9(1):1–8.

47. Kozakov D, Beglov D, Bohnuud T, Mottarella SE, Xia B, Hall DR, et al. How good is automated protein docking? Proteins: Structure, Function, and Bioinformatics. 2013;81(12):2159–66.

48. Kozakov D, Hall DR, Xia B, Porter KA, Padhorny D, Yueh C, et al. The ClusPro web server for protein–protein docking. Nature protocols. 2017;12(2):255–78.

49. Vajda S, Yueh C, Beglov D, Bohnuud T, Mottarella SE, Xia B, et al. New additions to the C lus P ro server motivated by CAPRI. Proteins: Structure, Function, and Bioinformatics. 2017;85(3):435–44.

50. Desta IT, Porter KA, Xia B, Kozakov D, Vajda S. Performance and its limits in rigid body protein-protein docking. Structure. 2020;28(9):1071–81. e3.

51. Wallace AC, Laskowski RA, Thornton JM. LIGPLOT: a program to generate schematic diagrams of protein-ligand interactions. Protein engineering, design and selection. 1995;8(2):127–34.

52. López-Blanco JR, Aliaga JI, Quintana-Ortí ES, Chacón P. iMODS: internal coordinates normal mode analysis server. Nucleic acids research. 2014;42(W1):W271–W6.

53. Grote A, Hiller K, Scheer M, Münch R, Nörtemann B, Hempel DC, et al. JCat: a novel tool to adapt codon usage of a target gene to its potential expression host. Nucleic acids research. 2005;33(suppl_2):W526–W31.

54. Bianchini G, Balko JM, Mayer IA, Sanders ME, Gianni L. Triple-negative breast cancer: challenges and opportunities of a heterogeneous disease. Nature reviews Clinical oncology. 2016;13(11):674–90.

55. Saxena M, van der Burg SH, Melief CJ, Bhardwaj N. Therapeutic cancer vaccines. Nature Reviews Cancer. 2021;21(6):360–78.

56. Acebes-Fernández V, Landeira-Viñuela A, Juanes-Velasco P, Hernández A-P, Otazo-Perez A, Manzano-Román R, et al. Nanomedicine and onco-immunotherapy: from the bench to bedside to biomarkers. Nanomaterials. 2020;10(7):1274.

57. Gjerstorff MF, Andersen MH, Ditzel HJ. Oncogenic cancer/testis antigens: prime candidates for immunotherapy. Oncotarget. 2015;6(18):15772.

58. Wang C, Gu Y, Zhang K, Xie K, Zhu M, Dai N, et al. Systematic identification of genes with a cancer-testis expression pattern in 19 cancer types. Nature communications. 2016;7(1):1–12.

59. Mahmoud AM. Cancer testis antigens as immunogenic and oncogenic targets in breast cancer. Immunotherapy. 2018;10(9):769–78.

60. Parvizpour S, Razmara J, Pourseif MM, Omidi Y. In silico design of a triple-negative breast cancer vaccine by targeting cancer testis antigens. BioImpacts: BI. 2019;9(1):45.

61. Burgess AW, Metcalf D. The nature and action of granulocyte-macrophage colony stimulating factors. 1980.

62. Inaba K, Inaba M, Romani N, Aya H, Deguchi M, Ikehara S, et al. Generation of large numbers of dendritic cells from mouse bone marrow cultures supplemented with granulocyte/macrophage colony-stimulating factor. The Journal of experimental medicine. 1992;176(6):1693–702.

63. Kim I-K, Koh C-H, Jeon I, Shin K-S, Kang T-S, Bae E-A, et al. GM-CSF promotes antitumor immunity by inducing Th9 cell responses. Cancer Immunology Research. 2019;7(3):498–509.

64. Alexander J, Sidney J, Southwood S, Ruppert J, Oseroff C, Maewal A, et al. Development of high potency universal DR-restricted helper epitopes by modification of high affinity DR-blocking peptides. Immunity. 1994;1(9):751–61.

65. Alexander J, Fikes J, Hoffman S, Franke E, Sacci J, Appella E, et al. The optimization of helper T lymphocyte (HTL) function in vaccine development. Immunologic research. 1998;18(2):79–92.

66. Alexander J, del Guercio M-F, Maewal A, Qiao L, Fikes J, Chesnut RW, et al. Linear PADRE T helper epitope and carbohydrate B cell epitope conjugates induce specific high titer IgG antibody responses. The Journal of Immunology. 2000;164(3):1625–33.

67. Wang QM, Sun SH, Hu ZL, Zhou FJ, Yin M, Xiao CJ, et al. Epitope DNA vaccines against tuberculosis: spacers and ubiquitin modulates cellular immune responses elicited by epitope DNA vaccine. Scandinavian journal of immunology. 2004;60(3):219–25.

68. Velders MP, Weijzen S, Eiben GL, Elmishad AG, Kloetzel P-M, Higgins T, et al. Defined flanking spacers and enhanced proteolysis is essential for eradication of established tumors by an epitope string DNA vaccine. The Journal of Immunology. 2001;166(9):5366–73.

69. Dolenc I, Seemüller E, Baumeister W. Decelerated degradation of short peptides by the 20S proteasome. FEBS letters. 1998;434(3):357–61.

70. Livingston B, Crimi C, Newman M, Higashimoto Y, Appella E, Sidney J, et al. A rational strategy to design multiepitope immunogens based on multiple Th lymphocyte epitopes. The Journal of Immunology. 2002;168(11):5499–506.

71. Sanches RC, Tiwari S, Ferreira LC, Oliveira FM, Lopes MD, Passos MJ, et al. Immunoinformatics design of multi-epitope peptide-based vaccine against Schistosoma mansoni using transmembrane proteins as a target. Frontiers in immunology. 2021;12:621706.

72. Ikai A. Thermostability and aliphatic index of globular proteins. The Journal of Biochemistry. 1980;88(6):1895–8.

73. Sanami S, Azadegan-Dehkordi F, Rafieian-Kopaei M, Salehi M, Ghasemi-Dehnoo M, Mahooti M, et al. Design of a multi-epitope vaccine against cervical cancer using immunoinformatics approaches. Scientific Reports. 2021;11(1):1–15.

74. Barlow D, Edwards M, Thornton J. Continuous and discontinuous protein antigenic determinants. Nature. 1986;322(6081):747–8.

75. Atassi MZ, MZ A, JA S. A PROPORAL FOR THE NOMENCLATURE OF ANTIGENIC SITES IN PEPTIDES AND PROTEINS. 1978.

76. Broughton SE, Hercus TR, Nero TL, Dottore M, McClure BJ, Dhagat U, et al. Conformational changes in the GM-CSF receptor suggest a molecular mechanism for affinity conversion and receptor signaling. Structure. 2016;24(8):1271–81.

77. Bibi S, Ullah I, Zhu B, Adnan M, Liaqat R, Kong W-B, et al. In silico analysis of epitope-based vaccine candidate against tuberculosis using reverse vaccinology. Scientific reports. 2021;11(1):1–16.

78. Ali M, Pandey RK, Khatoon N, Narula A, Mishra A, Prajapati VK. Exploring dengue genome to construct a multi-epitope based subunit vaccine by utilizing immunoinformatics approach to battle against dengue infection. Scientific reports. 2017;7(1):1–13.

